# What cross-boundary direction and intra-cluster coherence actually measure in RNA velocity benchmarks

**DOI:** 10.64898/2026.12.04.771427

**Authors:** Marko Živanović

**Affiliations:** Institute for Information Technologies, University of Kragujevac, Serbia

## Abstract

RNA velocity methods are judged by proxy measures computed from the velocity field and an annotated neighbourhood graph, because the quantity they estimate is not observed. Those proxies are validated where a developmental trajectory is present and are rarely required to be low where one is absent. We asked what they respond to, using a panel of nine method entries run over identical preprocessed input on four developmental datasets, one dataset of differentiated cells with no trajectory, and three internal controls built by removing the trajectory from the developmental datasets and refitting the model from raw counts.

Five results concern the measures rather than the methods. One of the nine entries returns another entry’s velocity field unchanged, identical element by element in all sixteen runs, so the panel contains eight distinct models and every count over it carries an invisible duplicate. Cross-boundary direction is not weak but undefined wherever the neighbourhood graph holds no pair of cells that crosses a boundary, and that is the ordinary rather than the exceptional case in a dataset of terminal cell types: at the neighbourhood size this benchmark uses, one of our three internal controls has no such neighbour for any of its four tested pairs and a second has one. That undefinedness is a property of the graph and not of the data alone, and we measure how it moves with the neighbourhood size. Local coherence, introduced here as the residual of intra-cluster coherence after the squared resultant length is removed, separates the control from the trajectory datasets in 28 of 29 paired comparisons, while the resultant length separates in 4 of 29, that is in the direction opposite to the one the field assumes: the dataset without a developmental trajectory has the more uniform velocity field. The two measures that do not separate reverse the side of chance they sit on between 1,000 and 2,000 retained genes, so their apparent direction is set by a preprocessing choice.

Removing the trajectory and refitting the model does not reproduce the control’s signature, in 12 of 24 comparisons. Removing the same cells while inheriting the velocity field from the full dataset does reproduce it, in 19 of 24. The effect is therefore a property of reading a fixed velocity field on a subset of the cells that produced it. We report no ranking of methods, and we make no claim that any of these measures detects whether a dataset contains a developmental trajectory.

## 1. Introduction

RNA velocity estimates the direction in which a cell is moving from a single static snapshot, by comparing unspliced and spliced counts of the same genes (La Manno et al., 2018). The original steady-state formulation was extended to transient states by a dynamical model (Bergen et al., 2020), and a dozen further methods have followed, among them deep generative models, multi-omic models and vector-field formulations. A user choosing between them has no direct way to check which is right, because the quantity being estimated is not observed in the data. The limitations of the approach itself have been examined (Bergen et al., 2021; Gorin et al., 2022). What has been examined less is the behaviour of the measures used to evaluate it.

In the absence of ground truth the field evaluates velocity estimates with proxy measures computed from the velocity field together with an annotated neighbourhood graph. Two of these are in common use. Cross-boundary direction correctness asks whether cells at the border between two annotated cell types have velocities pointing towards the expected successor type, and intra-cluster coherence asks whether neighbouring cells within a type agree in direction. Both were proposed with a representation-learning method for velocity (Qiao and Huang, 2021) and have since been used widely, including in the evaluation of subsequent methods (Gao et al., 2022). A method that scores well on them is taken to have recovered the developmental structure of the dataset.

The difficulty with a proxy measure is that it is usually validated only where the expected answer is positive. If a measure is high on datasets that contain a developmental trajectory, and has never been required to be low on a dataset that contains none, then a high value is not evidence of a trajectory; it is only evidence that the measure is high. The question this work asks is therefore narrow and empirical: on a panel of velocity methods run over the same inputs, what do these measures actually respond to?

We report five measures. Two come from the literature: cross-boundary direction and intra-cluster coherence, the first of them in a corrected form derived here. Three are introduced as controls on them rather than as new benchmarks. The resultant length of the unit velocity vectors is reported because it is the simplest global property of a velocity field and uses no neighbourhood graph at all. A closed-form null for cross-boundary direction is derived and subtracted, because the expected value of that statistic under permutation of the velocities is not zero and is proportional to the resultant length, so the raw value confounds direction with field uniformity; the corrected value is the one reported throughout. And local coherence, the residual of intra-cluster coherence after the squared resultant length is removed, separates the part of coherence that the global direction does not explain. The fifth is the participation ratio of the velocity field, an independent summary of its dimensionality that likewise uses no graph.

These are measured on nine method entries over four developmental datasets and one dataset of differentiated cells with no developmental trajectory, on three internal controls built by removing the trajectory from the developmental datasets, and, for the external control, across a fiftyfold range in cell number. The results concern the measures rather than the methods: one of the nine entries turns out not to be an independent estimate at all, one of the measures is frequently undefined rather than low, two have no stable direction, and the two that separate most strongly separate for reasons that the controls do not attribute to the presence of a trajectory.

This work does not rank velocity methods and does not argue that velocity estimates are uninformative. It argues that the measures currently used to judge them respond to the composition of the neighbourhood graph and to preprocessing choices, and that a benchmark resting on them inherits those responses.

## 2. Results

### 2.1 Overview

We examined five measures that are used to judge RNA velocity estimates, on a panel of nine method entries run over four developmental datasets and one external negative control, with every method given the same preprocessed input (Methods). Three internal controls were built from the trajectory datasets themselves, and the external control was subsampled across a fiftyfold range in cell number. Figure 1 states what each measure is computed from, and which of them use the neighbourhood graph; that distinction organises the sections below.

**Figure 1.**
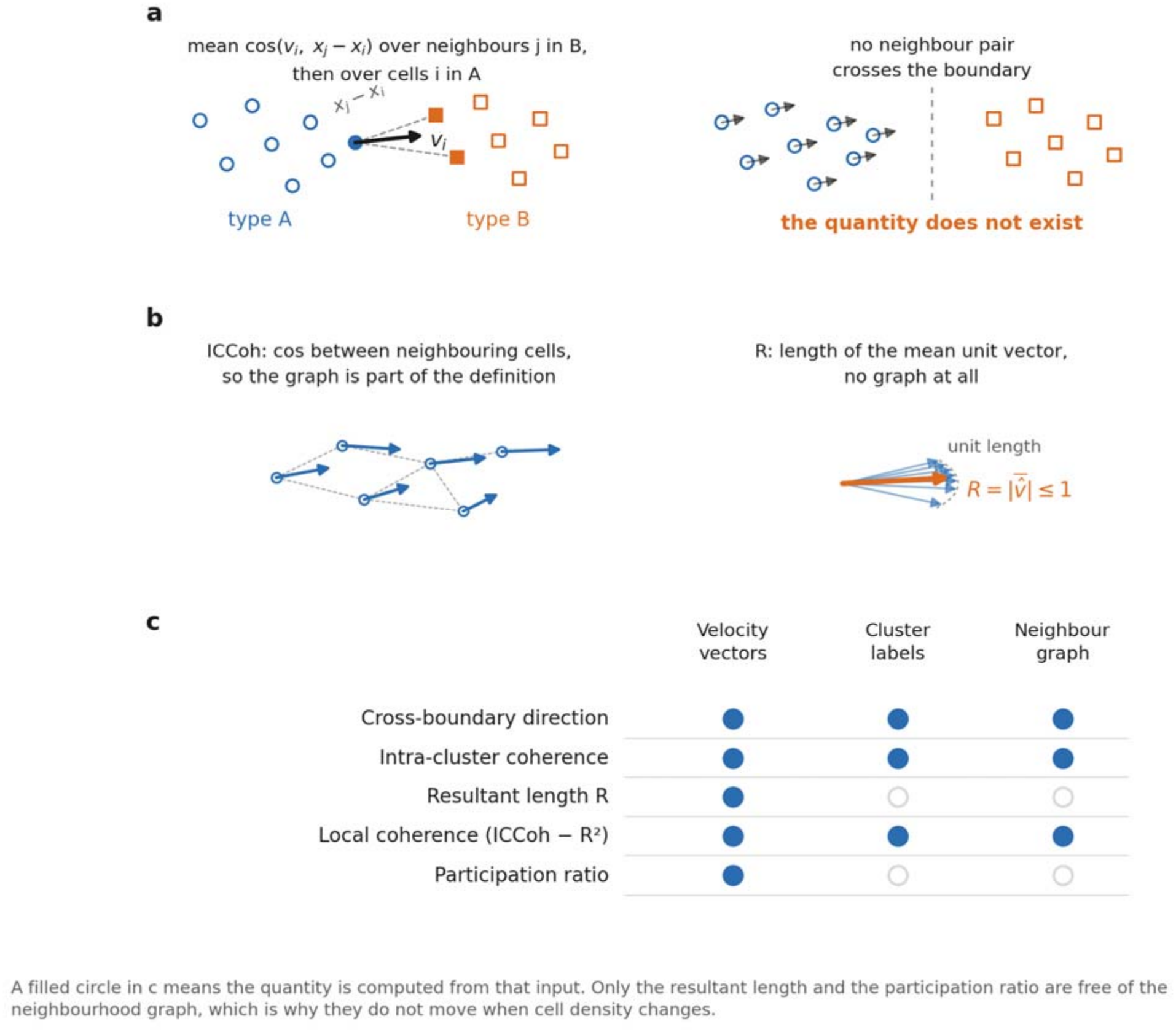
What each quantity is computed from. (a) Cross-boundary direction for an ordered pair of cell types: for a cell of type A that has neighbours of type B, the cosine between its velocity and the displacement to each such neighbour is averaged, and the value for the pair is the mean over cells of type A. Where no neighbour pair crosses the boundary, as on the right, there is nothing to average and the quantity does not exist rather than being small, which Section 2.3 shows is the ordinary case in a dataset of terminal types. (b) Intra-cluster coherence compares the velocities of neighbouring cells and so depends on the neighbourhood graph, whereas the resultant length is the length of the mean unit velocity vector and uses no graph at all; the dashed arc marks unit length, which the mean of unit vectors can never exceed. (c) The inputs each quantity is computed from. Only the resultant length and the participation ratio are independent of the neighbourhood graph by construction, and Section 2.6 measures that independence for the resultant length, which does not move as cell density rises while the two coherence measures increase.

The sections proceed from the panel and the statistics to the biology, rather than the other way round. Sections 2.2 and 2.3 concern what the panel and the measures are: one of the nine entries is not an independent estimate of a velocity field, and one of the five measures is frequently not defined at all. Sections 2.4 and 2.5 concern separation: which measures distinguish the trajectory datasets from the control, in which direction, and whether that direction survives a change in a preprocessing parameter. Section 2.6 asks what the measures track when the biology is held fixed and only the number of cells changes. Section 2.7 asks whether the separation can be attributed to the absence of a developmental trajectory, by removing one. Section 2.8 states what the five measures are and are not shown to track.

Every number reported in those sections has an entry in a claims list that was fixed before the figures were drawn. Two of the five figure scripts recompute their values and refuse to draw anything that disagrees with that list. A third refuses to draw if the fraction of defined pairs differs between methods, since its panel would then be an average over methods rather than the quantity it reports. The remaining two check only that their inputs are present.

### 2.2 One of the nine entries in the panel is not a velocity estimate

The panel is described as nine methods. One of them does not estimate a velocity field.

CellRank’s role in this pipeline is to build a transition matrix over cells from a velocity field that is supplied to it. The field it is supplied with here is produced in the same run by scVelo’s dynamical model: the runner calls scVelo’s dynamics recovery and its dynamical-mode velocity estimation, and only then constructs the CellRank kernel (Methods). Every quantity in this work is a function of the velocity vectors, the cluster labels and the neighbourhood graph, and none of them is a function of the transition matrix. The two entries must therefore return the same value for every measure we report.

They do, and not approximately. We compared the stored velocity matrices of the two entries directly, in all 16 runs: the four trajectory datasets at 1,000, 2,000 and 3,000 highly variable genes, the three internal controls at 1,000, and the external control at its single level of 600. The matrices are equal element by element, with a maximum absolute difference of exactly zero in every run, including the largest at 65,877 cells by 600 genes.

This is a statement about how the panel was assembled rather than about CellRank. A benchmark that counts this entry as a ninth method reports scVelo’s dynamical model twice, and every statistic computed over the panel inherits the duplication: the number of methods, the fraction of methods that agree, any ranking, and the denominator of every count. The duplication is invisible in the output, because the second copy looks like a method that happens to agree perfectly with the first.

We therefore treat the panel as eight distinct models for every comparison that rests on the strict set, and report the alternative in parallel. Figures 2, 3 and 5 exclude the duplicate and say so; Figures 4 and 6 retain all nine entries, because they are read within methods rather than across them, and the figures state which basis they use. Repeating the analyses with all nine entries changes no conclusion in this work (Section 2.4), which is expected: the ninth entry contributes a second copy of a value already present.

**Figure 2.**
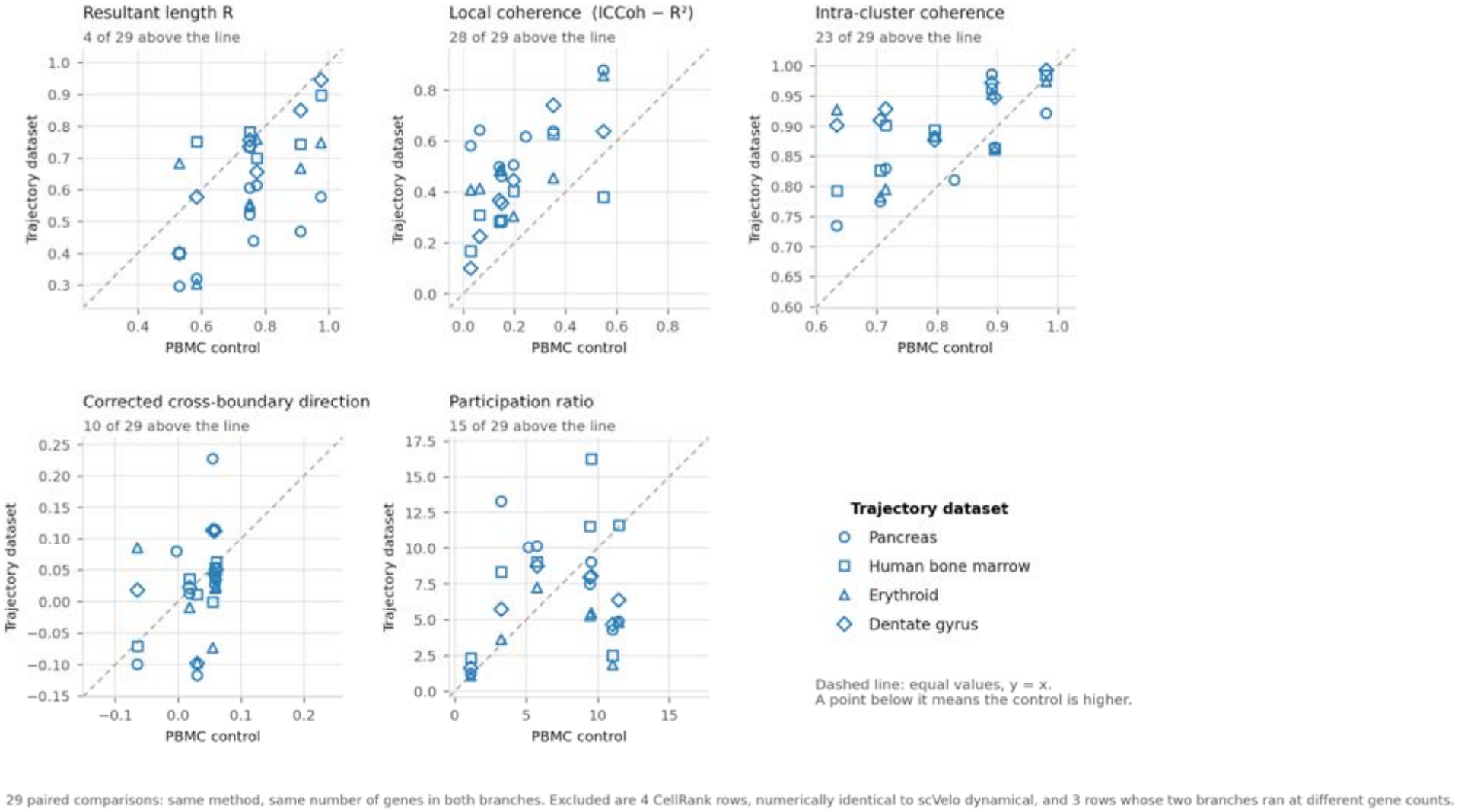
Trajectory datasets against the external control, paired by method. Each point is one comparison: the same method at the same number of genes, once on a trajectory dataset and once on the peripheral blood control. The horizontal axis is the control value and the vertical axis the trajectory value, so a point below the dashed line of equality means the control scores higher. Marker shape identifies the dataset and a single colour is used throughout, because green and orange are not distinguishable under protanopia and identity should not depend on colour. The panel shows the strict set of 29 comparisons: CellRank rows are excluded as numerical duplicates of scVelo dynamical, and the six comparisons whose two branches ran at different gene counts are excluded as a precaution, because corrected cross-boundary direction is expected to be biased towards zero when few genes are retained, a bias this work does not measure. Three of those six are CellRank rows already, so seven of the thirty-six are removed in all. The five measures are the resultant length, local coherence, intra-cluster coherence, corrected cross-boundary direction and the participation ratio.

**Figure 3.**
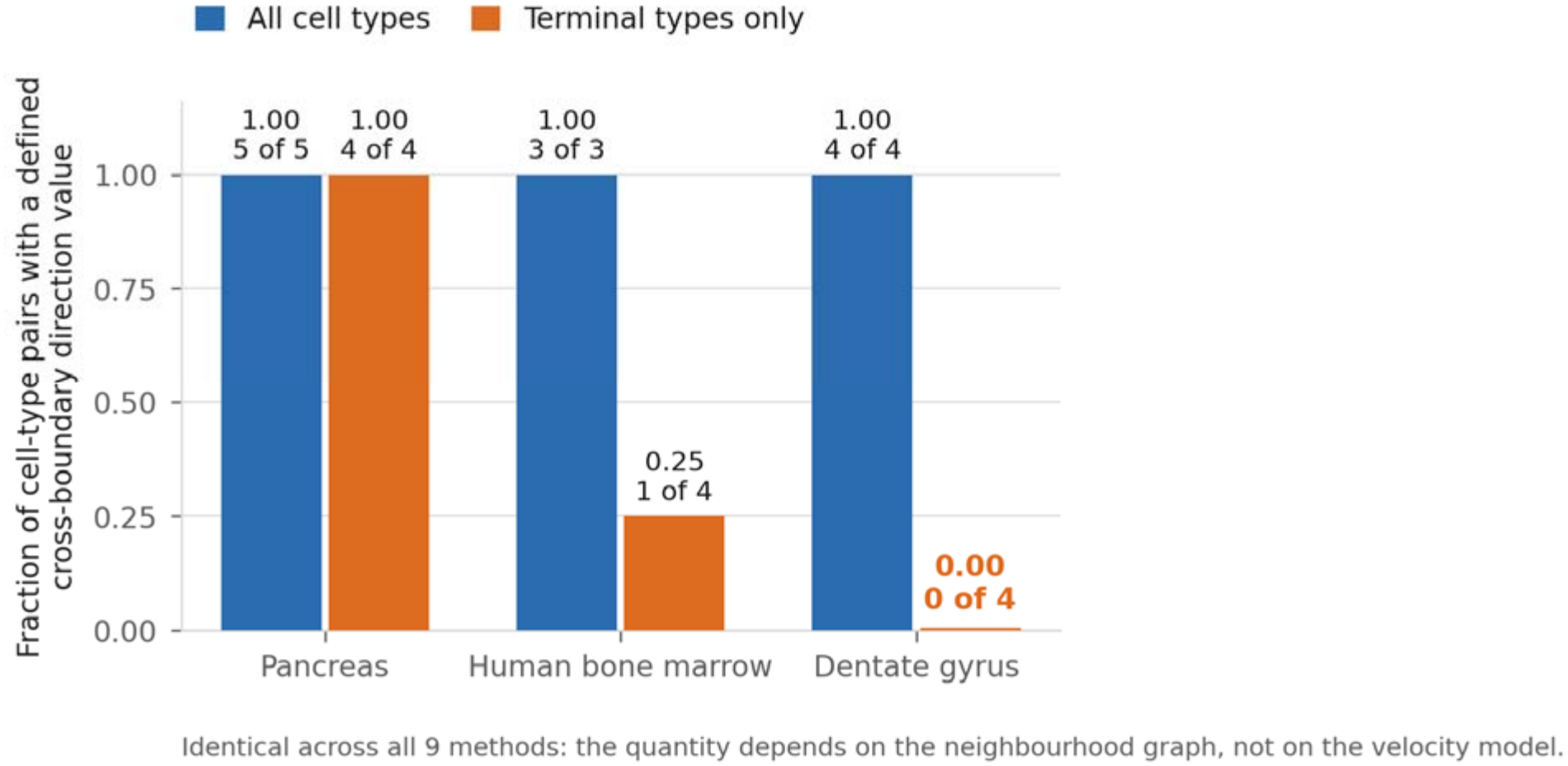
Fraction of cell-type pairs for which cross-boundary direction is defined, shown for each parent dataset and for its terminal-types-only control. The fraction is identical across all nine methods in every run shown, which is measured and not derived. A fraction of zero is drawn as a rule on the baseline with an emphasised label, because an invisible bar is precisely the case that carries the result.

**Figure 4.**
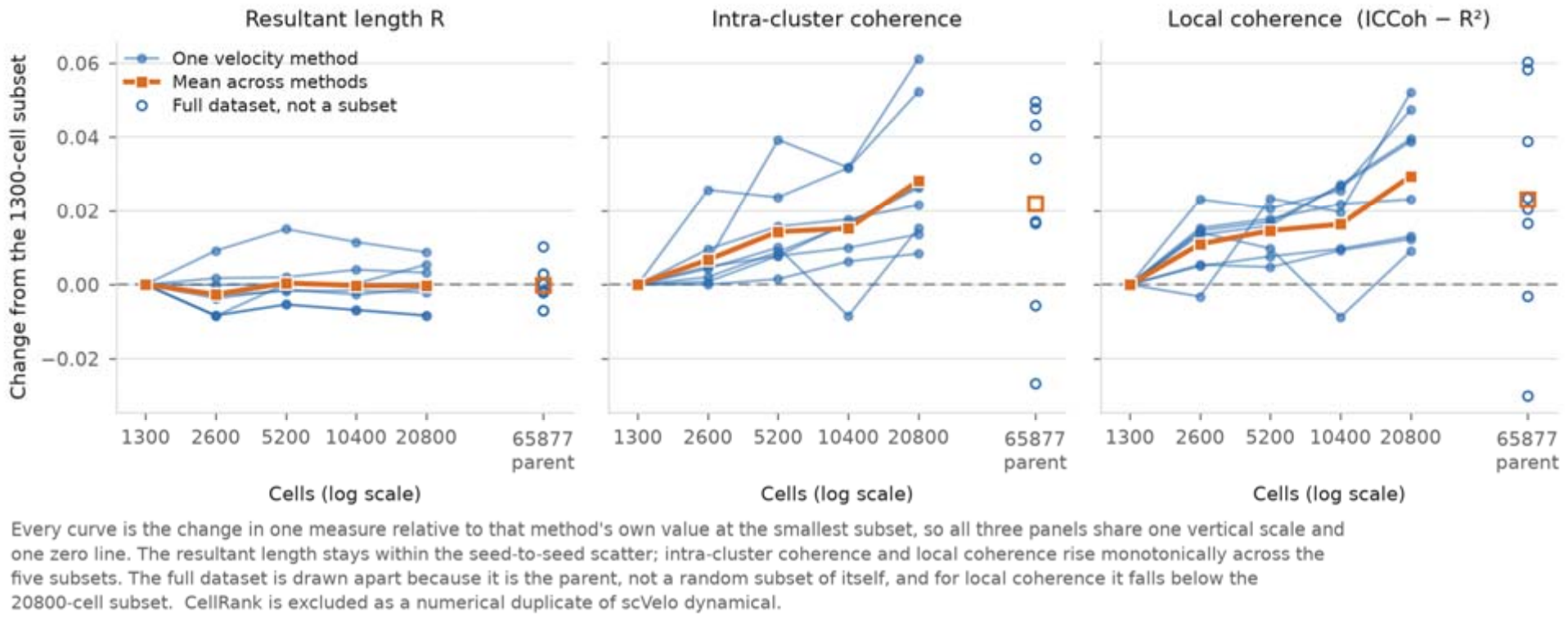
Change in each measure relative to that method’s own value at the smallest subset of the external control, against cell number on a logarithmic scale. Each thin line is one velocity method and the heavier line is the mean across methods. All three panels share one vertical scale and one zero line: the three measures live on different absolute scales, and giving each panel its own axis would turn seed-to-seed scatter into an apparent trend. The full dataset is drawn apart from the trend because it is the parent and not a random subset of itself, and for local coherence its value falls below that of the largest subset.

**Figure 5.**
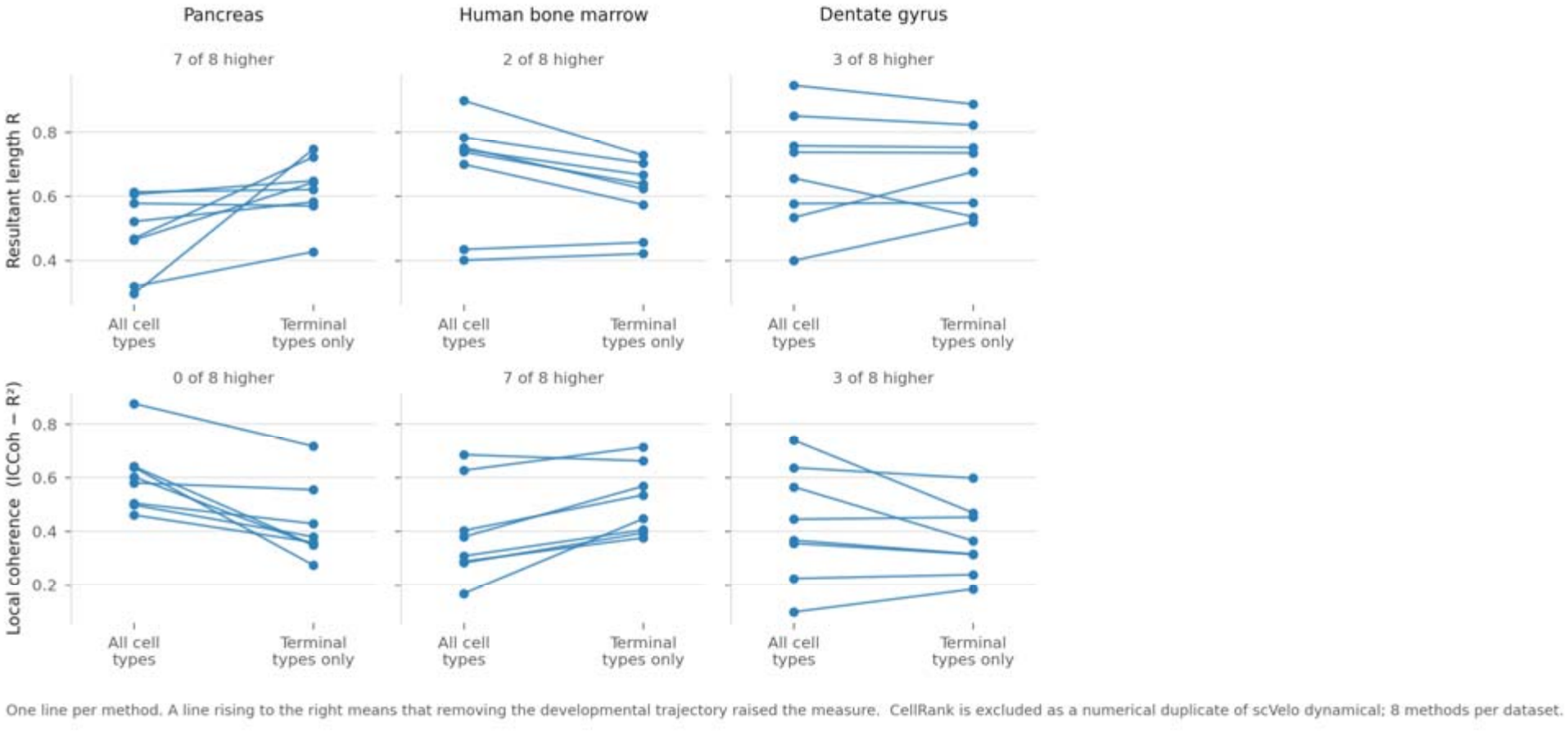
Full dataset against the terminal-types-only control, with one line per method. Rows are the resultant length and local coherence; columns are pancreas, human bone marrow and dentate gyrus. A line rising to the right means that removing the developmental trajectory raised the measure. The vertical axis is shared within each row so that datasets can be compared. CellRank is excluded as a numerical duplicate of scVelo dynamical, leaving eight methods per dataset. No reference line for the external control is drawn, because its gene count was selected against a different target and the comparison would be made on different dimensions.

**Figure 6.**
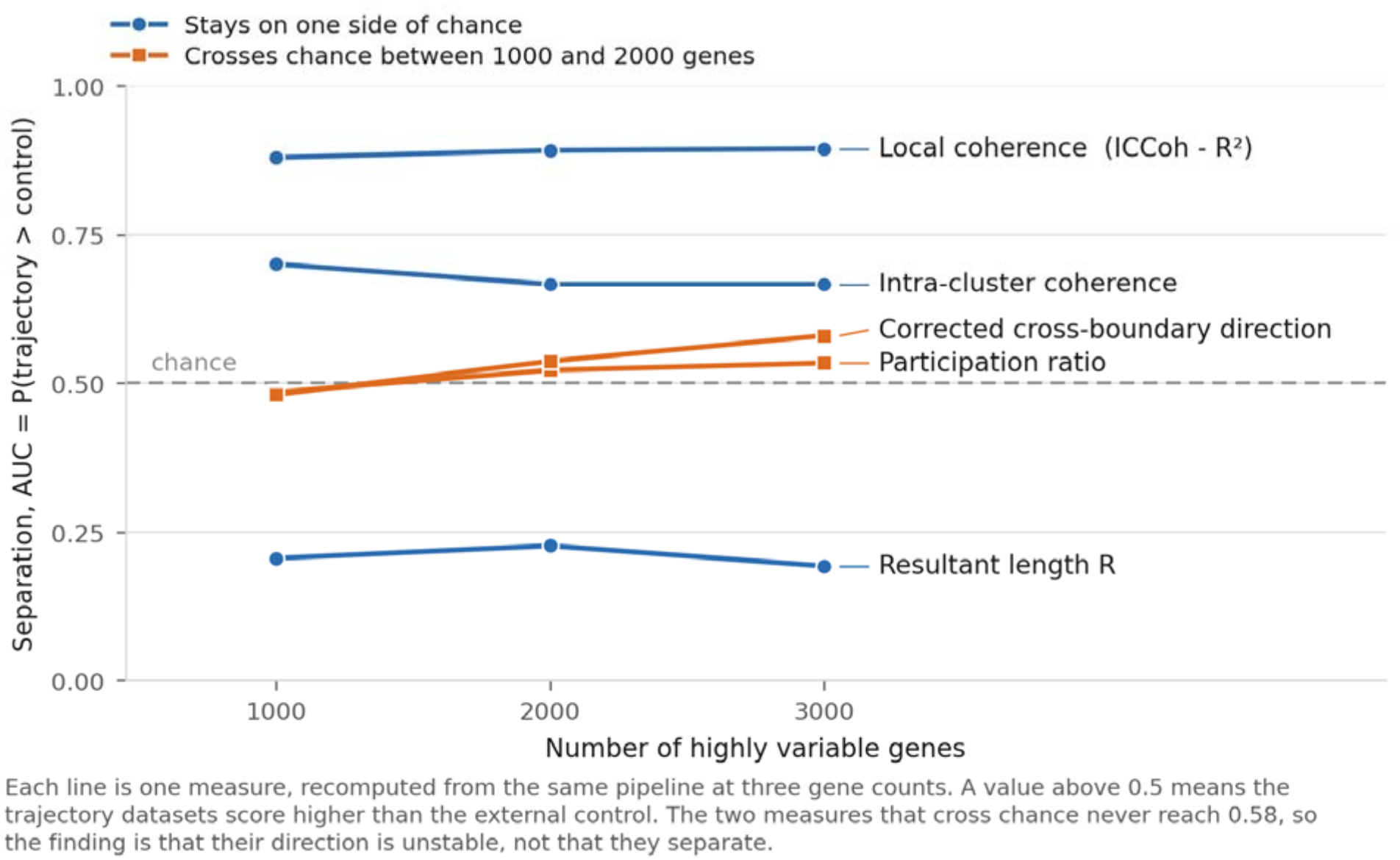
Separation against the number of highly variable genes, for five measures. The vertical axis is the probability that a value drawn from a trajectory dataset exceeds a value drawn from the control, and the dashed line at one half is chance. Identity is carried by the label on each line rather than by colour; the two colours mark only whether a measure stays on one side of chance or crosses it. The two measures that cross reach 0.580 and 0.534 at most, so the result is the instability of their direction rather than separation.

### 2.3 The statistic is undefined, not merely weak, where no boundary is crossed

Cross-boundary direction is not defined for every pair of cell types. It asks whether the velocity of cells of type A, at the border with type B, points towards B, and it is computed over neighbour pairs that cross that border. Where the neighbourhood graph contains no such pair, there is nothing to average and the quantity does not exist.

That case is not hypothetical. It is the ordinary case in a dataset of terminal cell types.

We built three internal controls from datasets already in the benchmark: pancreas, human bone marrow and dentate gyrus, each reduced to its terminal types and then passed through the entire pipeline again from the raw counts (Methods). Their pair lists are not inherited from the parent datasets, because a control retains no developmental transition; the pairs are formed between the terminal clusters that remain and they are not transitions at all (Section 4.6). On the graph the pipeline builds, in the parent datasets the statistic is defined for every pair tested: 5 of 5, 3 of 3 and 4 of 4. In the controls it is defined for 4 of 4 pairs in pancreas, 1 of 4 in bone marrow and 0 of 4 in dentate gyrus (Figure 3). In the dentate gyrus control all 36 values, nine methods over four pairs, are undefined.

The fraction is identical across all nine methods, which is measured and not assumed: it turns on whether the graph holds a pair of cells that crosses the boundary rather than on the velocity model, and the small differences between the stored graphs reported in Section 4.2 do not change which pairs are defined here. No method recovers it and no choice of model changes it.

Two properties of the graph do change it, and both are measured rather than argued. The first is the neighbourhood size. Rebuilding the graph at sizes from 5 to 150 neighbours on the same cells raises the fraction of defined pairs monotonically in every one of the sixteen runs. In the dentate gyrus control it stays at zero up to 100 neighbours and reaches 0.47 at 150; in the bone marrow control it stays at 0.25 up to 75 and reaches 0.47 from 100 onwards. The second is how the graph is built. At the same neighbourhood size, a graph built in gene space rather than on principal components lowers the fraction from 1.00 to 0.75 in the dentate gyrus parent dataset, for all nine methods and all three gene levels. A reported fraction therefore belongs to a graph and not to a dataset, and the neighbourhood size and construction have to be given with it.

This has a consequence for anyone reading a reported cross-boundary value. Undefined pairs do not announce themselves: they enter the average as missing values and are skipped, so a figure computed over four pairs and a figure computed over one are printed identically. A reported value is therefore uninterpretable unless the number of defined pairs is given beside it. We report it for every value in this work.

### 2.4 The external control separates, and for the resultant length it separates the wrong way

If these measures detect the presence of a developmental trajectory, a dataset without one should score low. We tested that directly, using a peripheral blood mononuclear cell dataset as an external negative control against the four trajectory datasets of the benchmark.

One preprocessing step is not optional here. Corrected cross-boundary direction is expected to be biased towards zero when few genes are retained, because the null that is subtracted is estimated on the same small set of genes as the raw value, so a comparison between a control with few usable genes and a trajectory dataset with many would risk being decided by the gene count rather than by the biology. We therefore matched the number of genes between the two branches of every comparison by drawing random subsets (Methods). That bias was not measured here; the matching is a precaution taken before the comparison and not a correction for a measured effect. Of the 36 available comparisons, 29 remain after excluding CellRank, whose values are numerically identical to scVelo dynamical (Section 2.2), and the six comparisons whose two branches nonetheless ran at different gene counts. Three of those six are themselves CellRank comparisons, so the two exclusions overlap and seven rows are removed in all rather than ten. Results are reported for both the strict set and the full set, and no conclusion depends on the choice.

We summarise each measure by the fraction of paired comparisons in which the trajectory value exceeds the control value, and by the probability that a trajectory value drawn at random exceeds a control value drawn at random, written below as AUC. An AUC of 0.5 means no separation; below 0.5 means the control scores higher.

Three of the five measures separate, and one of the three separates in the direction opposite to the one the benchmark assumes (Figure 2). Local coherence, the residual of intra-cluster coherence after removing the square of the resultant length, is higher on trajectory datasets in 28 of 29 comparisons, AUC 0.849. Intra-cluster coherence itself separates less well, AUC 0.706, and the squared resultant length separates in the opposite direction, AUC 0.285 on the same 29 comparisons. The residual therefore outperforms both of its own components, which is the first result of this section: what distinguishes the trajectory datasets is not how uniformly velocity points within a cluster, nor how strong the mean direction is, but the part of the former that the latter does not explain.

The resultant length is the measure that separates the wrong way, and this is the second and less comfortable result. The trajectory value exceeds the control in only 4 of 29 comparisons, AUC 0.266, with a median of 0.656 against 0.752 on the control. The dataset with no developmental trajectory has the more uniform velocity field. A measure that is read as evidence of directed differentiation is higher where no differentiation is taking place.

The remaining two measures do not separate at all. Corrected cross-boundary direction is higher on trajectories in 10 of 29 comparisons, AUC 0.421, and the participation ratio in 15 of 29, AUC 0.430. The cross-boundary value here is reported before the subspace correction described in Section 4.5, which moves it to 0.420. Neither is distinguishable from chance, and the participation ratio is independent of the resultant length, so its failure is not a restatement of the resultant length result.

None of this changes under filtering. Repeating the comparison with the full 36 rows, with the CellRank duplicate removed, with the unmatched gene counts removed, and with both removed, moves every AUC by at most 0.067 and reverses no sign. The two measures that do not separate are, however, not stable in another respect, which Section 2.5 takes up.

### 2.5 Where there is no separation, the analyst chooses the sign

The number of highly variable genes retained before a velocity model is fitted is an analyst’s decision. No principled value exists; published pipelines use anything from a few hundred to several thousand. We therefore repeated the entire comparison of Section 2.4 at three levels, 1000, 2000 and 3000 genes, recomputing every velocity model from the raw counts at each level. Because the strict filtering of Section 2.4 was derived only at 1000 genes, the comparison here uses all 36 rows at every level, so that the three levels are read on the same basis.

For the three measures that separate, nothing moves (Figure 6). The resultant length gives 0.207, 0.228 and 0.194; local coherence 0.880, 0.892 and 0.895; intra-cluster coherence 0.701, 0.667 and 0.667. None of the three crosses 0.5 at any level, and none changes which side of chance it sits on. The conclusions of Section 2.4 are not an artefact of one preprocessing choice.

For the two measures that do not separate, the sign is not a property of the data. Corrected cross-boundary direction gives 0.481, 0.537 and 0.580, with the trajectory value exceeding the control in 13, then 18, then 19 of 36 comparisons; the value at 1,000 genes is reported before the subspace correction described in Section 4.5, which moves it to 0.475. The participation ratio gives 0.485, 0.522 and 0.534, with 20, then 22, then 23 of 36. Both rise monotonically and both cross chance between 1000 and 2000 genes. An investigator who retained 1000 genes would report that these measures are slightly higher on the control; one who retained 2000 would report the opposite; and nothing about the data distinguishes the two reports.

This must be read strictly in one respect. The largest values reached are 0.580 and 0.534, which are close to chance. The result is not that either measure begins to separate when more genes are retained. The result is that neither measure has a direction of its own, and that the instability of the sign is a symptom of the absence of separation rather than a second, independent defect. The measures that carry real separation do not move.

The participation ratio adds one further caution, about how such a measure is summarised. Its median is higher on the trajectory datasets at all three levels, 7.363, 8.101 and 7.571 against 5.760 on the control, while its paired comparisons stay near one half. The unpaired summary therefore suggests a difference that the paired comparison does not support, because the two groups are not matched by method. Corrected cross-boundary direction does not show this discrepancy: its median and its paired fraction cross together, the median moving from 0.025 at 1000 genes, below the control value of 0.030, to 0.040 and 0.041 above it.

Two practical consequences follow. A reported value for any of these measures is uninterpretable without the gene count beside it, just as a cross-boundary value is uninterpretable without the number of defined pairs (Section 2.3). And a measure whose separation is indistinguishable from chance should not be reported with a direction at all, because the direction is supplied by the pipeline rather than by the biology.

### 2.6 The graph-based measures depend on cell density; the resultant length does not

The external control is not only a different tissue. It is also far larger: 65,877 cells against 2,930 to 9,815 in the trajectory datasets. Whether that matters is not a matter of opinion, because the three measures differ in whether they use the neighbourhood graph at all.

The resultant length does not. It is the norm of the mean unit velocity vector taken over all cells, so a random subsample estimates the same quantity and no dependence on cell number is expected. The measurement confirms it. We drew random subsets of the control at 1,300, 2,600, 5,200, 10,400 and 20,800 cells, three seeds each, holding the velocity field fixed from the model fitted on the full dataset and rebuilding the neighbourhood graph on each subset (Methods). For every method the resultant length changes by at most 0.0087 between the smallest and the largest subset, against a seed-to-seed standard deviation of up to 0.0068, and the mean across methods never moves by more than 0.0026 (Figure 4, left panel). Averaged over methods the value is 0.7561 at 1,300 cells and 0.7562 at both 20,800 and the full dataset, but that agreement to four decimal places is partly an artefact of averaging methods whose individual values range from 0.52 to 0.98, and the per-method bound is the result we rely on.

Intra-cluster coherence and local coherence do use the graph, and both rise monotonically as cells are added. Relative to the 1,300-cell subset, the mean change across methods is +0.0067, +0.0143, +0.0152 and +0.0282 for intra-cluster coherence, and +0.0110, +0.0146, +0.0164 and +0.0294 for local coherence (Figure 4, middle and right panels). The pattern is monotone under the mean and under the median, with and without the CellRank duplicate. The four figures above are means over the eight distinct entries; taken over all nine the change at 20,800 cells is +0.0308 for intra-cluster coherence, and that is the basis on which the scaling comparison below is quoted.

The mechanism follows from the construction, and we tested it directly rather than leaving it as an inference. The neighbourhood size is fixed for every dataset in this benchmark and held fixed across the subsets here, so a sparser subset’s nearest neighbours lie further apart in expression space and the velocities compared across them agree less. What these two measures track is therefore the density of the neighbourhood graph at a fixed neighbourhood size, rather than cell number as such.

The test is to vary the neighbourhood size while the cells stay the same. We rebuilt the graph at 5, 10, 15, 30, 50, 75, 100 and 150 neighbours on every one of the sixteen runs and recomputed all five measures (Figure 7, panels A and B). Intra-cluster coherence falls monotonically with the neighbourhood size in fifteen of the sixteen, and local coherence follows it. The resultant length and the participation ratio do not move at all, which is not a result but a condition of the experiment being wired correctly, since neither uses the graph. The size of the effect behaves as the mechanism requires: from 5 to 150 neighbours intra-cluster coherence falls by 0.126 in pancreas at 1,000 genes and by 0.141 in the dentate gyrus control, but by only 0.039 in the peripheral blood control, where 65,877 cells already put the nearest neighbours close together. That dataset is also the one exception to monotonicity, and the departure is 0.0003, well inside the range over which the measure is read. Adding cells at a fixed neighbourhood size and removing neighbours at a fixed number of cells therefore act on the same quantity, the distance spanned by the neighbourhood, and the measures that use the graph follow it while those that do not are unmoved.

**Figure 7.**
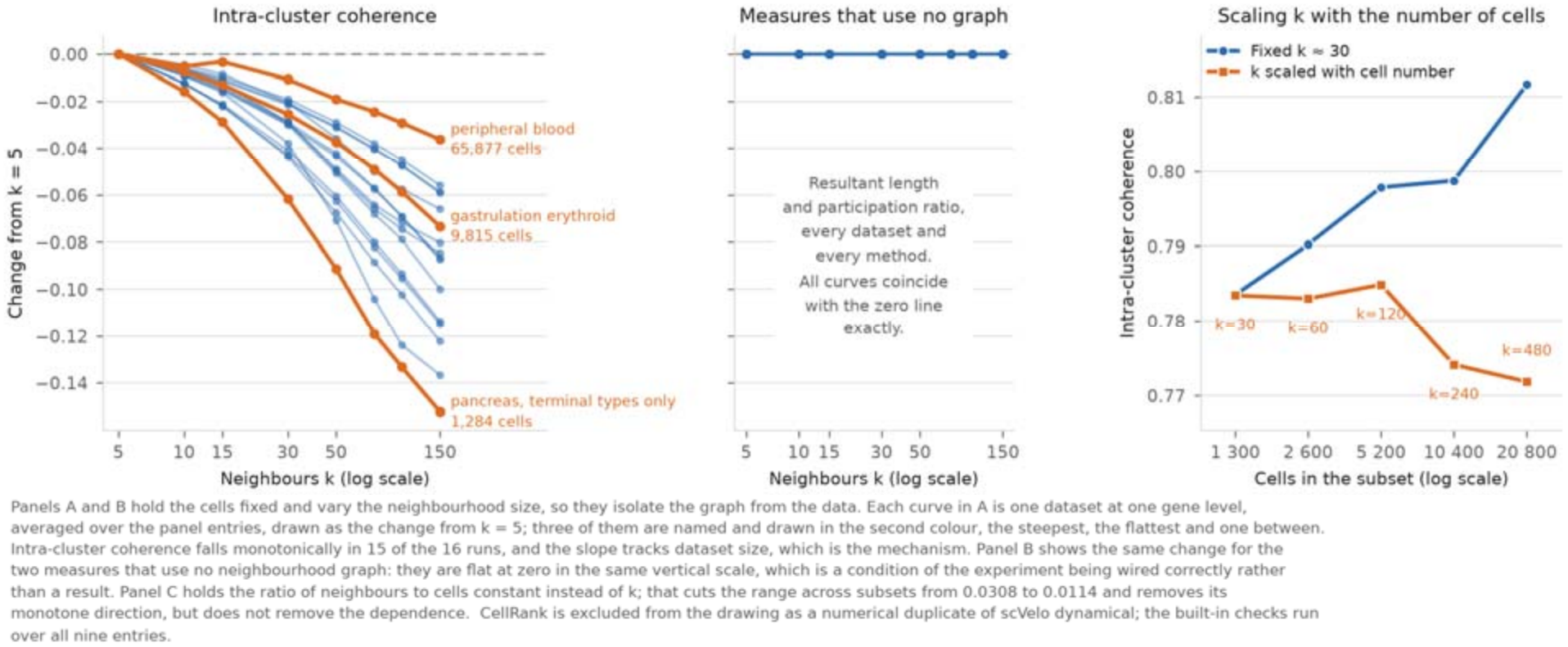
What changes with the neighbourhood and what does not. Panels A and B hold the cells fixed and vary the number of neighbours, which separates the graph from the data. Each curve in A is one dataset at one gene level, averaged over the panel entries and drawn as the change from five neighbours; three curves are named and drawn in the second colour, the steepest, the flattest and one between. Intra-cluster coherence falls monotonically in fifteen of the sixteen runs, and the slope tracks dataset size, which is the mechanism: the peripheral blood control, with 65,877 cells, already has its neighbours close together and moves least. Panel B shows the same change for the two measures that use no neighbourhood graph, on the same vertical scale. Their flatness is a condition of the experiment being wired correctly rather than a result, and the figure script refuses to draw if either of them moves. Panel C holds the ratio of neighbours to cells constant instead of the number of neighbours; that reduces the range across subsets from 0.0308 to 0.0114 and removes its monotone direction, but does not remove the dependence, so the neighbourhood size still has to be reported with every coherence value.

Two consequences matter beyond this dataset. The first is that the same mechanism accounts for an observation in Section 2.7, where random subsets of a full dataset lowered intra-cluster coherence in all 24 comparisons; that is not a second phenomenon. The second is that a reported intra-cluster or local coherence value is not comparable between datasets of different size at a fixed neighbourhood size. The datasets compared here span more than a twentyfold range in cell number, and the subsample series of the control spans fiftyfold, at one neighbourhood size throughout.

Scaling the neighbourhood size with the number of cells is the obvious remedy, and it works only in part. Holding the ratio of neighbours to cells constant across the same subsample series, which gives 30 neighbours at 1,300 cells and 480 at 20,800, reduces the range of intra-cluster coherence across sizes from 0.0308 to 0.0114 and removes its monotone direction, leaving a pattern that rises and then falls (Figure 7, panel C). It does not remove the dependence. Reporting the neighbourhood size with every value remains necessary, and matching cell numbers between the datasets being compared is the only step that removes the difference in density outright.

One further property of the graph has to be separated from cell number, because the two were entangled in how these subsets were built. The parent run’s graph comes from the pipeline, over principal components; the graph on each subset is rebuilt in gene space (Section 4.7). At the same neighbourhood size and on the same cells, that difference in construction alone moves intra-cluster coherence by a median of 0.0118 and by up to 0.0617 across the 143 combinations of dataset, gene level and method for which the two graphs carry the same number of neighbours. The grid is sixteen runs by nine entries; the single combination left out is Dynamo on the bone marrow internal control, whose stored neighbour list repeats the cell’s own index in two rows, so there the counts cannot be matched. The subsample series above is internally consistent, since every subset is built the same way, so the changes relative to the 1,300-cell subset are unaffected. The comparison between a subset and the full dataset is not, and we therefore rest the size result on the series and not on that one comparison.

For the comparison in Section 2.4 the confound runs against the result rather than towards it. The control is the largest dataset, so its graph is the densest and its coherence should be the highest of all; measured, it is the lowest, 0.828 against 0.875 for intra-cluster coherence and 0.197 against 0.492 for local coherence. The dependence, 0.028 to 0.061 depending on the summary statistic, is well below the separation of 0.295 for local coherence, but it is of the same size as the separation of 0.047 for intra-cluster coherence, so for that measure the magnitudes alone do not settle the question. The direction does: the control has the densest graph and the lowest value on both measures, so adjusting for density would widen the gap reported in Section 2.4 for either of them, not close it. The resultant length, for which the graph is irrelevant by construction, separates on its own.

### 2.7 The separation is not reproduced by removing the trajectory

Section 2.4 showed that the external control separates from the trajectory datasets. If that separation reflects the absence of a developmental trajectory, then removing the trajectory from a trajectory dataset should reproduce it. It does not.

Across the three internal controls the resultant length rose in 12 of 24 comparisons, which is chance. The twenty-four are the eight distinct entries on each of the three datasets, CellRank being excluded here as elsewhere. The direction, however, is not weakly positive: it is dataset-specific. R rose in 7 of 8 comparisons in pancreas, in 2 of 8 in bone marrow and in 3 of 8 in dentate gyrus (Figure 5). Local coherence reverses the pattern. It fell in all 8 comparisons in pancreas and rose in 7 of 8 in bone marrow.

An effect whose sign depends on which dataset it is measured in, and on which of two related measures is read, is not a weak effect. It is the absence of one, with the choice of dataset contributing more than the manipulation.

Two things follow. First, the separation in Section 2.4 cannot be attributed to the absence of a trajectory: the one manipulation that removes a trajectory while holding tissue, protocol and laboratory fixed does not reproduce it. Second, the external control is confounded. The control dataset differs from the four trajectory datasets in tissue, in protocol and in sequencing depth as well as in the absence of a trajectory. Section 2.6 excludes cell number for the resultant length, and for the two coherence measures it shows that cell number acts against the separation rather than towards it, but neither result touches tissue, protocol or depth. Which of those differences carries the separation is not tested here.

We therefore make no claim that any of these measures detects whether a dataset contains a developmental trajectory.

There is one variant of the same manipulation that does reproduce the signature, and the difference between the two variants is the useful result. We repeated the subsetting without refitting, a protocol we call the half control: the velocity field was taken from the model trained on the full dataset and then read on a subset of its cells (Methods). Under that protocol the terminal subset acquires the external control’s signature. The resultant length exceeds that of random subsets of the same size in 19 of 24 comparisons, and in each dataset separately, 6 of 8, 6 of 8 and 7 of 8, with a median of 0.723 against 0.609. Local coherence is lower, in 16 of 24. Random subsets of the same size leave the resultant length unchanged, 8 of 24 with medians of 0.609 and 0.609, so the shift follows from which cells are kept and not from the smaller sample.

The same cells, selected in the same way, therefore give a control-like signature when the velocity field is inherited from the full dataset, and no signature at all when the field is estimated from the subset. The effect is a property of reading a fixed velocity field on a subset of the cells that produced it, not of the tissue being developmentally terminal. A control that subsets the data without refitting the model reports an effect that refitting removes.

This attribution covers the resultant length and not the two coherence measures. Random subsetting on its own lowers intra-cluster coherence in all 24 comparisons and local coherence in 22 of 24, so for those two the random arm is not a neutral reference, and the difference between the terminal and the random subset cannot be assigned to the choice of cells. We rest the result on the resultant length and report the coherence measures without that interpretation.

### 2.8 What the five measures are shown to track

Taken together the sections above do not establish that any of the five measures detects whether a dataset contains a developmental trajectory. They do establish what three of them respond to, and the summary below states each finding once, with the section that carries it.

Two findings are about the panel and the statistics rather than about the data. One of the nine entries returns the velocity field of another entry unchanged, so every count and every ranking computed over the panel carries an invisible duplicate (Section 2.2). And cross-boundary direction is undefined rather than weak wherever no neighbour pair crosses a boundary, which is the ordinary case once a dataset is reduced to its terminal types, and an undefined value is printed in the same way as a measured one (Section 2.3).

Two are about separation and point in uncomfortable directions. Local coherence separates the trajectory datasets from the external control strongly, and outperforms both of the quantities it is built from, while the resultant length separates in the direction opposite to the one the field assumes (Section 2.4). The two measures that do not separate are worse than merely uninformative, because the direction in which they appear to point is set by the number of genes the analyst retains rather than by the data (Section 2.5).

One is about what the coherence measures are made of. Both are computed over a neighbourhood graph of fixed size and rise with the density of that graph as cells are added, while the resultant length, which uses no graph, does not move (Section 2.6). The mechanism is measured and not inferred: holding the cells fixed and varying the neighbourhood size moves the two coherence measures and leaves the other two untouched. A coherence value is therefore not comparable between datasets of different size, and scaling the neighbourhood size with the number of cells reduces that dependence without removing it.

The last concerns attribution, and it is the one that constrains the rest. Removing the developmental trajectory and refitting the model does not reproduce the control’s signature, while removing the same cells without refitting does (Section 2.7). What that pair of controls isolates is not a property of terminal tissue.

Three claims are therefore not made anywhere in this work. We do not rank the methods. We do not claim that any of these measures recognises the absence of a developmental trajectory. And we do not identify which of the remaining differences between the control and the trajectory datasets, tissue, protocol or sequencing depth, carries the separation that Section 2.4 reports, because the experiments here do not separate them.

Two limits of the account above are worth stating here rather than leaving to the Methods. The bias of corrected cross-boundary direction at low gene counts, which decides how the gene counts are matched in Section 2.4, is a precaution and not a measured effect. And for two of the nine entries the control branch of each comparison carried many genes with no finite velocity, so the two branches were not in the same subspace; recomputing those control values on the genes each method actually models moves no AUC by more than 0.0062 and changes no sign, but the discrepancy is real and is reported in Section 4.5.

## 3. Discussion

Benchmarks are how a field decides which methods to use, and the measures inside a benchmark are how it decides which outputs are good. We did not set out to rank RNA velocity methods. We asked what the measures used to rank them respond to, and the answer is that three of the five respond to things other than the presence of a developmental trajectory, while two have no direction of their own.

Two of the problems are structural and would survive any amount of additional data. A panel entry that returns another entry’s velocity field unchanged inflates every count computed over the panel, and it does so invisibly, because a duplicate presents as a method that agrees perfectly. A measure that is undefined for a pair of cell types presents in the same way as a measured one, because missing values are skipped silently in the average. Neither is a subtle statistical issue; both are bookkeeping, and both can be fixed by reporting the number of distinct models rather than the number of entries, and the number of defined pairs beside every cross-boundary value.

The result about the resultant length is the one we expect to be argued with. A more uniform velocity field is read in this literature as evidence of directed differentiation, and the dataset in our panel with no developmental trajectory has the more uniform field. One reading is that a population of differentiated cells carries a single dominant direction, whether of technical or compositional origin, while a dataset containing several branching trajectories carries several directions by construction and therefore a shorter resultant. We have not tested that reading and offer it only as the obvious candidate; what the measurement supports is the narrower statement that uniformity does not indicate differentiation in this panel.

The dependence of the two coherence measures on cell density has a practical consequence that reaches beyond this work. Both are computed over a neighbourhood graph of fixed size, so adding cells tightens the neighbourhoods and raises the measure, and benchmarks routinely compare datasets that differ by more than an order of magnitude in cell number at a single neighbourhood size. The minimum remedy is to report the neighbourhood size with every value. Matching cell numbers between the datasets being compared removes the difference in density directly. Scaling the neighbourhood size with density is the other candidate, and we tested it: holding the ratio of neighbours to cells constant cuts the dependence by a factor of about 2.7 and removes its monotone direction, but a residual of 0.0114 remains. Scaling helps and does not suffice, which makes reporting the neighbourhood size the one step no one can skip.

The control result is the one we would most want others to adopt. Removing the developmental trajectory from a dataset and refitting the model does not reproduce the signature of the external control. Removing the same cells and inheriting the velocity field from the full dataset does reproduce it. A control of the second kind is cheaper, and it is the kind that a reader would accept without comment, which is precisely the problem: it reports an effect that refitting removes. Any control that subsets cells after a velocity model has been fitted is measuring the behaviour of a fixed field read on fewer cells, not the behaviour of the biology that the subset represents.

The limits of what we did are as important as the findings. The work rests on one panel, five datasets and a single external control, and the external control differs from the trajectory datasets in more than the one property it was chosen for. We did not identify which of those differences carries the separation. One method in the panel, veloVI, is constrained to 56 genes by the control, so comparisons that include it between methods are not valid and are not reported. Six of thirty-six comparisons ran at unequal gene counts; they are excluded from the strict set and reported in the full set rather than discarded. For two further entries the control branch of each comparison was not restricted to the genes those methods actually model, so the two branches of those comparisons sat in different subspaces; the effect on every AUC is below 0.0062 and no sign changes, but the matching described in Section 4.5 was incomplete and we say so rather than let a later reader find it.

One limit that stood in an earlier version of this work has since been closed. The dependence of coherence on graph density was inferred from the definitions and from a monotone pattern; it is now measured directly, by varying the neighbourhood size at a fixed number of cells (Section 2.6).

What we would do next follows from those limits rather than from the findings. A second external control, matched to a trajectory dataset in tissue, protocol and sequencing depth and differing only in the absence of a trajectory, would address the confound that Section 2.7 leaves open. Measuring the low-gene-count bias of corrected cross-boundary direction would turn the precaution of Section 2.4 into a number. And fixing the number of genes before the measures are computed, rather than choosing it afterwards, would remove the degree of freedom that Section 2.5 shows is currently setting the sign of two of the five measures.

None of this argues that RNA velocity estimates are uninformative. It argues that the quantities currently used to judge them do not measure what their names suggest, and that a benchmark built on them will reward a method for the composition of its neighbourhood graph and for preprocessing choices made before it ran.

## 4. Methods

### 4.1 Datasets

Five datasets are used, all obtained through scVelo’s own loaders: pancreas (3,696 cells, UMAP basis; Bastidas-Ponce et al., 2019), human bone marrow (5,780, t-SNE; Setty et al., 2019), gastrulation erythroid (9,815, UMAP; Pijuan-Sala et al., 2019), dentate gyrus (2,930, UMAP; Hochgerner et al., 2018) and peripheral blood mononuclear cells (65,877, t-SNE; Zheng et al., 2017). The loader name for each is recorded in the dataset configuration file in the repository. Supplementary Table S1 records, for each dataset, the source publication, the repository accession and the digest of the exact file the pipeline processed. The cell counts are those of the scVelo distributions; of the five, only the bone marrow count of 5,780 is also a number reported in the source publication, where it is replicate 1.

Ground-truth cell-type transitions for three of the four trajectory datasets are taken from Luo et al. (2026), Table S2. For dentate gyrus the pairs are drawn from the canonical path reported in Bergen et al. (2020), and four pairs are tested: nIPC to neuroblast, neuroblast to immature granule, immature granule to mature granule, and the oligodendrocyte branch OPC to OL. The radial glia-like to nIPC step of that path is not among the pairs tested.

Two qualifications are recorded with the datasets rather than left to the reader. In dentate gyrus, two of the four pairs begin in very small clusters, nIPC with 19 cells and OPC with 53, and are therefore less reliable than the other two. In the peripheral blood control, the four pairs are not differentiation transitions at all. They were chosen only because the clusters are adjacent in expression space, so that cross-boundary direction has neighbour pairs to average over. Any directional signal measured on them is false by construction, and they must not be read as ground truth.

### 4.2 Preprocessing

Preprocessing is identical for every method, so that differences between methods cannot come from the input. Identical here means identical parameters and identical order of operations. The methods run in isolated software environments whose library versions are not all the same (Section 4.3), so the code path is not bit-identical between methods. This does not affect any comparison reported here, because every comparison in this work is paired within a method: the same method on a trajectory dataset against the same method on a control, computed in the same environment. Genes are filtered at a minimum of 20 shared counts, counts are normalised, log-transformed, and highly variable genes are then selected with the Seurat flavour at 1,000, 2,000 and 3,000 genes. Principal components are computed with 30 components; the neighbourhood graph is requested with 30 neighbours over 30 principal components, and first and second moments use the same settings.

Method-specific adapters are permitted where a method requires them, and each is recorded in that run’s metadata.

The graph that is actually stored departs from that request, and we state the measurement rather than the configuration. Counting the neighbour lists in the stored runs, after removing each cell’s own index where the list contains it, gives 29 neighbours on pancreas, human bone marrow and dentate gyrus and their internal controls, and 30 on gastrulation erythroid and the peripheral blood control, for eight of the nine entries. Dynamo departs from those eight on every one of the sixteen runs: it stores 29 neighbours throughout, and on the three datasets where we compared the lists directly its neighbours differ in content and not only in count, while the other eight share a byte-identical list within each run. The configuration is identical for all of them, so the difference arises inside Dynamo’s own environment, between that configuration and what it writes out, and we have not identified the step. Nothing in this work compares a value across methods at a fixed graph, and every comparison is paired within a method, so no result reported here depends on the number being the same. It does mean that the neighbourhood size is a measured property of each run rather than a constant of the benchmark, and that the figure of 30 should not be quoted as if it were exact.

Two datasets depart from the three gene levels, and in both cases the reason is a property of the data rather than a choice. The external control is gene-poor: at full size the shared-count filter leaves a pool of 601 genes in the peripheral blood dataset, and fewer at smaller sizes, 156 genes at 10,000 cells, 252 at 20,000 and 416 at 40,000. Those three counts come from a separate check of the filter and not from the subsample series of Section 4.7, which runs from 1,300 to 20,800 cells. Each is a single draw without replacement at the seed the pipeline uses by default, and repeating the draw moves the count by up to ten genes. A highly variable gene axis therefore does not exist on this dataset. Rather than lower the filter for one dataset, which would make preprocessing differ between datasets, the control is run at a single level of 600 genes selected from that pool. The three internal controls are run at a single level of 1,000 genes, because the terminal-types-only subsets are small and the higher levels would exceed their usable pools.

One neighbourhood size is requested for every dataset, across a range in cell number from 2,930 to 65,877, and the same size is held across the subsets of the external control, which reach down to 1,300 cells. Section 2.6 shows that this choice is not neutral for the two coherence measures, and measures how much of their behaviour it accounts for.

### 4.3 Velocity methods

The panel comprises nine entries: CellRank (Lange et al., 2022), Dynamo (Qiu et al., 2022), MultiVelo (Li et al., 2023), scVelo in dynamical mode and in stochastic mode (Bergen et al., 2020), UniTVelo (Gao et al., 2022), velocyto (La Manno et al., 2018), VeloVAE (Gu et al., 2022) and veloVI (Gayoso et al., 2024). A tenth runner, veloAE, is implemented but produced no completed runs and is excluded, with the cause recorded in the repository. Section 2.2 shows that one of the nine entries is not an independent estimate of a velocity field, so the panel contains eight distinct models.

Four of the nine entries are produced by the scVelo package in different modes. The entry labelled velocyto is scVelo’s deterministic mode, which implements the steady-state model of the original velocyto method rather than the velocyto package itself; the scVelo stochastic and scVelo dynamical entries are that package’s other two modes; and CellRank is built on the dynamical mode, as Section 2.2 describes. The three scVelo modes are genuinely different estimators of the velocity field. Only the fourth entry duplicates one of them.

Every run records the name of the environment it was computed in, and the versions in Table 1 were read from those environments.

**Table 1.** Software environment of each panel entry.

| **Entry** | **Velocity implementation** | **scanpy** | **anndata** | **numpy** | **scipy** |
|---|---|---|---|---|---|
| CellRank | cellrank 2.0.7 over scVelo dynamical | 1.11.5 | 0.11.4 | 1.26.4 | 1.15.2 |
| Dynamo | dynamo-release 1.5.3 | 1.11.5 | 0.10.9 | 2.4.6 | 1.17.1 |
| MultiVelo | multivelo 0.1.5 | 1.11.5 | 0.11.4 | 1.26.4 | 1.15.2 |
| scVelo dynamical | scvelo 0.3.4, dynamical mode | 1.11.5 | 0.12.19 | 1.26.4 | 1.17.1 |
| scVelo stochastic | scvelo 0.3.4, stochastic mode | 1.11.5 | 0.12.19 | 1.26.4 | 1.17.1 |
| UniTVelo | unitvelo 0.2.5.2 | 1.11.5 | 0.11.4 | 2.2.6 | 1.15.2 |
| velocyto | scvelo 0.3.4, deterministic mode | 1.11.5 | 0.12.19 | 1.26.4 | 1.17.1 |
| VeloVAE | velovae 0.1.2 | 1.9.6 | 0.11.4 | 1.26.4 | 1.15.2 |
| veloVI | velovi 0.3.1, scvi-tools 1.4.2 | 1.11.5 | 0.12.19 | 1.26.4 | 1.17.1 |

Two entries in Table 1 deserve a remark. VeloVAE runs against an older scanpy than the rest, 1.9.6 against 1.11.5, because its dependency constraints do not admit the newer release. And CellRank runs in a different environment from scVelo dynamical, with a different anndata and a different scipy, yet their velocity matrices are identical element by element (Section 2.2); the duplication is therefore a property of the model and not an artefact of the environment. The CellRank entry runs CellRank 2 (Weiler et al., 2024), the second major version of the framework introduced by Lange et al. (2022), and the veloVI entry carries out inference through scvi-tools (Gayoso et al., 2022).

Supplementary Table S1 gives the citation for every piece of software named here, together with the versions of the general scientific libraries, which this table does not carry. The analysis itself was carried out in Python 3.10.21 with scanpy (Wolf et al., 2018), anndata (Virshup et al., 2024), NumPy (Harris et al., 2020), SciPy (Virtanen et al., 2020), scikit-learn (Pedregosa et al., 2011), pandas (McKinney, 2010) and Matplotlib (Hunter, 2007), and the two deep-learning entries run on PyTorch (Ansel et al., 2024).

### 4.4 Measures

Let the velocity vector of cell i be v_i, the same vector normalised to unit length v-hat_i, the expression coordinates x_i, and N(i) the set of nearest neighbours of i in the shared graph.

Cross-boundary direction for an ordered pair of cell types (a, b) is computed over cells i of type a that have at least one neighbour of type b. For each such cell, the cosine between v_i and the displacement x_j minus x_i is taken for every neighbour j of type b and averaged; the pair value is the mean of those per-cell values. Where no cell of type a has a neighbour of type b there is nothing to average and the quantity is undefined, which Section 2.3 shows is the ordinary case in a dataset of terminal types.

Intra-cluster coherence is computed per cluster. For each cell, the cosine between v_i and v_j is taken over neighbours j in the same cluster and averaged; the cluster value is the mean of those per-cell values, and the reported value is the mean over clusters.

The resultant length R is the norm of the mean unit velocity vector taken over all cells with non-zero velocity. The neighbourhood graph does not enter it, which is why Section 2.6 finds it invariant to cell number while the two coherence measures are not.

The null value for cross-boundary direction is available in closed form. Averaged over permutations of the velocity vectors, the expected cosine for one cell reduces to m_v dot d-hat, where m_v is the mean unit velocity vector, so the null is proportional to R. Corrected cross-boundary direction is the raw value minus this null, computed with identical masking and identical nesting, so that the correction and the quantity it corrects are defined on exactly the same cells.

Local coherence is intra-cluster coherence minus the square of the resultant length, formed within each run before any averaging. Where a value is reported as a mean over repeated gene draws, the squared resultant length in it is therefore the mean of the squares and not the square of the reported mean; the two differ by the variance across draws, which is why the squared resultant length and the resultant length do not give the same AUC in Section 2.4.

The participation ratio is computed from the unit velocity vectors after centring. With G their Gram matrix, the ratio is the square of the trace of G divided by the sum of the squared entries of G. It requires at least ten cells with non-zero velocity.

The AUC reported in Section 2.4 is the probability that a trajectory value exceeds a control value, with ties counted as one half, taken over every pairing of the two groups. The negative group is assembled one control value per comparison and not one per method, so a method that contributes four comparisons contributes its control value four times, while scVelo dynamical, which the gene-count exclusions reduce to a single comparison in the strict set, contributes its control value once. The construction is worth stating because it is why an AUC can move between the strict and the full set while the paired-win counts stay the same.

### 4.5 Matching the number of genes

Methods do not model the same number of genes, and two of them return a non-finite velocity for most genes, so measures computed on their raw outputs live in different subspaces and are not comparable between methods. A gene counts as usable for a method when that method returns a finite velocity for it in every cell.

For each method, the number of genes used in a comparison is set to that method’s own gene count on the external control, and the trajectory dataset is reduced to a random subset of that size, drawn without replacement from its usable pool under a fixed seed. Where the usable pool is smaller than the target, the count falls to the pool size; this is the origin of the six of thirty-six comparisons that ran at unequal gene counts and that Section 2.4 excludes from the strict set.

One consequence must be stated plainly. The control run of veloVI retains 56 genes, so every veloVI comparison in this work is computed at 56 genes. Comparisons within veloVI remain valid; comparisons between veloVI and other methods do not, and no ranking that includes veloVI is reported.

A second consequence was found after the analysis was complete, and the matching above is therefore not as symmetric as that description implies. The target count is taken from the width of the control’s velocity matrix rather than from the number of genes that matrix actually models. For seven of the nine entries the two coincide. For CellRank and scVelo dynamical they do not: on the external control those matrices are 600 columns wide but only 66 columns carry a finite velocity in every cell, while the trajectory branch of the same comparison is reduced to between 409 and 600 genes drawn from its own usable pool, the target being the width of the control matrix and the usable pools at this gene level running from 409 to 823. The control branch of those comparisons therefore sat in a 66-dimensional subspace padded with zeros, and the trajectory branch did not.

We measured what that costs instead of arguing about it. Zero columns leave the norm of a velocity vector and the angle between two velocity vectors unchanged, so the resultant length, intra-cluster coherence, local coherence and the participation ratio are identical either way, which the recomputation confirms to machine precision. Only the cross-boundary measures move, because they also use the expression coordinates, which are not padded. Recomputing both affected control values on the genes each method models shifts the corrected cross-boundary direction of that control from −0.0026 to +0.0046, and shifts the AUC of the full comparison from 0.4815 to 0.4753 and of the strict comparison from 0.4209 to 0.4197. The largest shift in any measure on any of the four filtered sets is 0.0062, the paired-win counts do not change, and no measure crosses chance. The conclusions in Section 2.4 are therefore unaffected, and the defect is recorded here because it would otherwise be found later by someone else.

### 4.6 Negative controls

Three kinds of negative control are used and they are not interchangeable.

The external control is the peripheral blood dataset, a population of differentiated cells with no developmental trajectory, but also a different tissue, protocol and sequencing depth.

The internal controls retain only the terminal cell types of a trajectory dataset and then recompute gene filtering, highly variable gene selection, principal components, the neighbourhood graph and the moments over those cells alone, so that the velocity model carries no information from the progenitors that were removed.

The pair list of an internal control is not inherited from its parent. The parent’s pairs are developmental transitions, and a control that retains only terminal types contains none, so its pairs are formed between the terminal clusters that remain, chosen because they are adjacent in expression space and therefore give cross-boundary direction neighbour pairs to average over. As in the peripheral blood control, any directional signal measured on them is false by construction and must not be read as ground truth. One consequence is visible in Section 2.3: a control can carry more pairs than its parent, as bone marrow does with three pairs in the parent and four in the control, and the pair counts of the two are therefore not comparable.

The half control removes the same cells but inherits the velocity field from the model fitted on the full dataset, rebuilding only the neighbourhood graph. Section 2.7 shows that these two differ in outcome, and that the second reproduces an effect the first removes.

### 4.7 Subsampling the external control

Random subsets of the external control were drawn at 1,300, 2,600, 5,200, 10,400 and 20,800 cells, with three seeds at each size, giving fifteen subsets per method. The velocity field was taken from the model fitted on the full dataset and indexed to the subset; the neighbourhood graph was rebuilt on each subset with the same number of neighbours as the parent run. Clusters with fewer cells than a fixed minimum were dropped from the pair list at each size.

The rebuilt graphs differ from the parent’s in one respect that has to be stated. The parent run’s graph comes from the pipeline and is built over principal components; the subset graphs are built directly in gene space. Every subset is built the same way, so the series is internally consistent and the changes relative to the smallest subset are unaffected. A comparison between a subset and the full dataset, however, carries both a change in cell number and a change in construction, and Section 2.6 reports how large the second is on its own: a median of 0.0118 in intra-cluster coherence and at most 0.0617. The size result is therefore read off the series.

The second experiment in Section 2.6 holds the cells fixed instead. On each of the sixteen runs the graph was rebuilt at 5, 10, 15, 30, 50, 75, 100 and 150 neighbours, in gene space throughout, and all five measures recomputed. The neighbour list was computed once at the largest size and truncated for the smaller ones, which gives the same result as building each one separately because the neighbours are returned in order of distance. The scaling experiment uses the same subsets as above with the number of neighbours set proportional to the number of cells, anchored at 30 neighbours for 1,300 cells.

### 4.8 Computation

All runs were performed on the CINECA GAIA system under allocation FENIX2501-034, with one isolated software environment per method.

## Supporting information

Supplementary Table S1. Key resources

## Supplementary figures

Section 2.2 states that the analyses are also reported with all nine entries of the panel retained. These are those versions. No conclusion in the manuscript depends on the choice.

**Figure S1.**
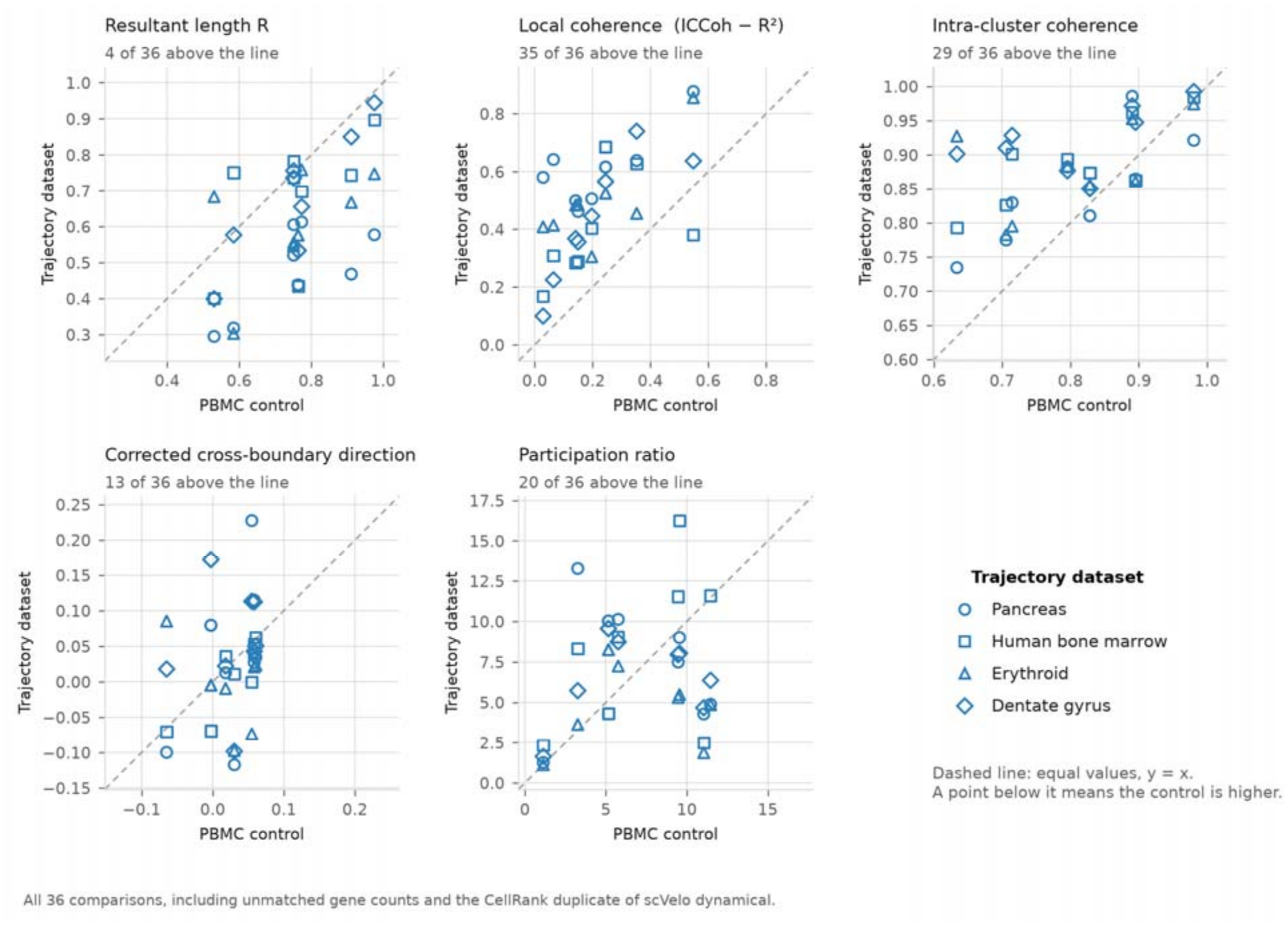
As Figure 2, with all 36 comparisons retained: the unmatched gene counts and the CellRank duplicate of scVelo dynamical are both included. The counts above each panel change with the denominator, and no sign reverses.

**Figure S2.**
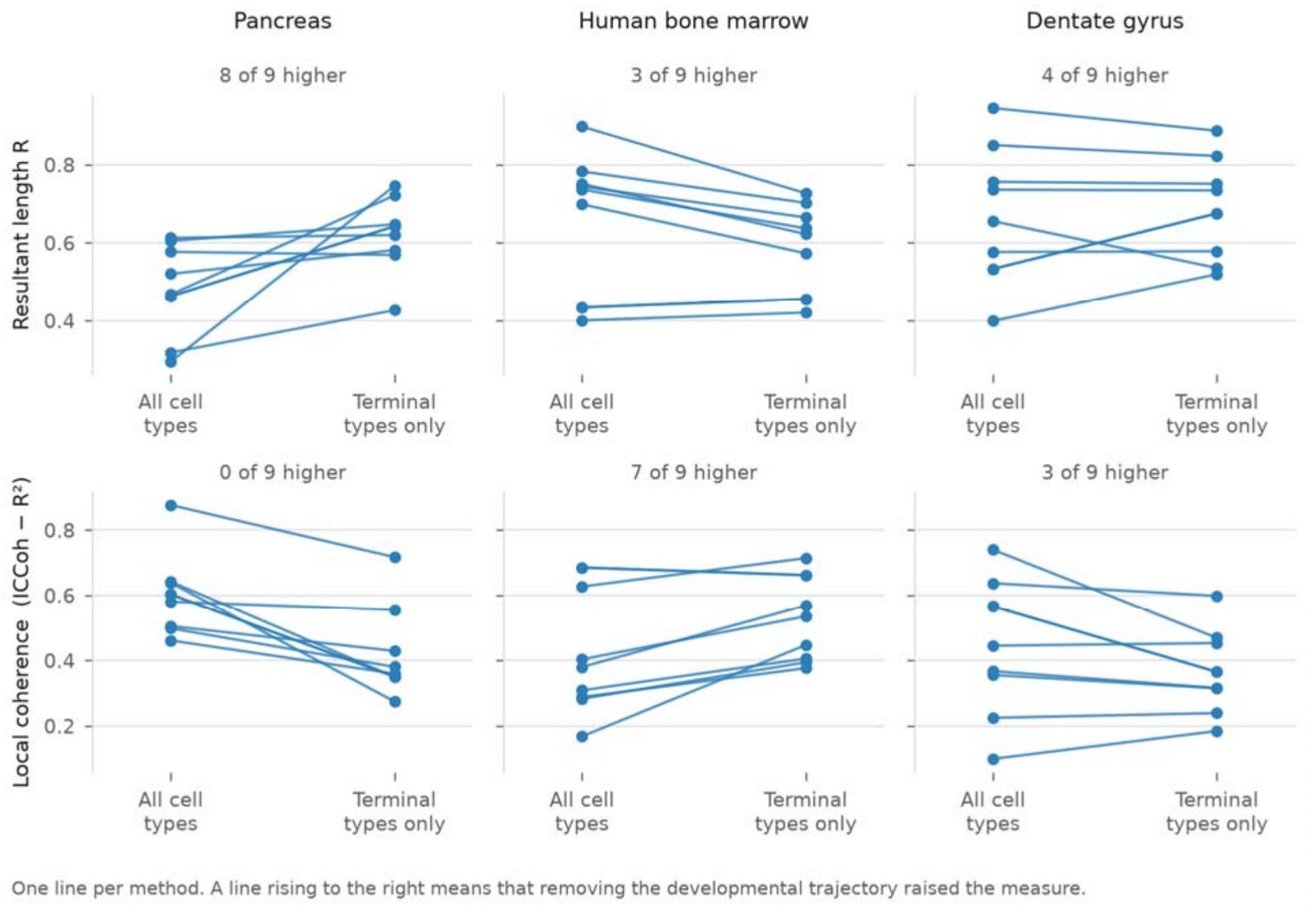
As Figure 5, with all nine entries retained, so that the CellRank duplicate of scVelo dynamical appears as a second identical line in every panel.

## Data and code availability

All five datasets are public and were obtained through scVelo’s own loaders; the loader name and the expected cell count for each are recorded in the dataset configuration file in the repository. No new data were generated. Supplementary Table S1 lists, for every dataset, the source publication, the repository accession and the sha256 digest of the exact file the pipeline processed. The loader addresses are not pinned to a release, so the digest is what identifies the file. For dentate gyrus the loader was re-run on 4 December 2026 and returned a file identical to the archived one byte for byte; the other four were not re-tested.

The pipeline, the nine method runners, the evaluation scripts and the scripts that draw every figure in this work are released publicly on GitHub and archived on Zenodo. The repository is https://github.com/zivanovicmkg/FENIX and the archived release is doi:10.5281/zenodo.24842147. The claims list that records every number reported here, the file it came from and the statistic used to compute it is held by the author and available on request.

Two limitations of the provenance record should be stated rather than left to be discovered. The metadata written with each run stores a commit identifier that predates part of the analysis code, so that identifier does not reconstruct the exact state that produced the results. The code that did produce them is the state recorded in the repository history on the dates given in the claims list, and the figures regenerate from it. The second is narrower. The per-run metadata does not record the neighbourhood size, although Sections 2.6 and 4.2 show that this parameter sets the level of both coherence measures. The configuration requests 30 neighbours for every run, but the realised neighbourhood is 29 or 30 and differs between methods within one dataset (Section 4.2), so the run record cannot be used to recover the value a given result was computed at. It has to be counted from the stored neighbour list, which is what we did. Recording the realised neighbourhood size per run is the single change to the pipeline that we would make first.

## Acknowledgement

This work was supported by computing and storage resources provided through the PRACE-FENIX 2025 Call for Proposals (Project No. FENIX2501-034) on the GAIA Cloud infrastructure hosted at CINECA, Italy. The research was funded by the Ministry of Science, Technological Development and Innovation of the Republic of Serbia, contract number 451-03-33/2026-03/200378 (Institute for Information Technologies Kragujevac, University of Kragujevac).

## Appendix. Where each result is reported

Each result in Section 2 is tagged with the entries of the claims list that carry it and with the figure that shows it. The claims list itself, which records for every number the file it came from and the statistic used to compute it, is held by the author and available on request.

| **Section** | **Claims** | **Figure** |
|---|---|---|
| 2.1 |  | none |
| 2.2 | T9. | none, the result is numerical |
| 2.3 | T8, T17, T18. | fig3_cbdir_defined.png. |
| 2.4 | T2, T3, T4, T5. | fig2_paired_control.png. |
| 2.5 | T12. | fig6_auc_vs_genes.png. |
| 2.6 | T1, T14, T15, T16, T18, T19. fig4_size_dependence.png carries T1 and T14; fig7_k_dependence.png carries T16 and T19; T18 has no figure of its own. | none |
| 2.7 | T6, T7, T13. | fig5_internal_control.png. (T13 has no figure of its own) |
| 2.8 |  | none |

