## Supplementary Table S1. Key resources for "What cross-boundary direction and intra-cluster coherence actually measure in RNA velocity benchmarks"

What five RNA velocity proxy measures respond to: a controlled benchmark of nine method entries. M. Zivanovic, Institute for Information Technologies, University of Kragujevac. Preprint, 4 December 2026.

| **RESOURCE** | **SOURCE** | **IDENTIFIER** |
| --- | --- | --- |
| **Deposited data** | | |
| Mouse pancreatic endocrinogenesis, E15.5; 3,696 cells | Bastidas-Ponce et al., 2019 | GEO: GSE132188 (BioProject PRJNA546282; SRA SRP200419). Retrieved with scvelo.datasets.pancreas(). File pancreas_raw.h5ad, 52,477,898 bytes, sha256 9e3e459eca00ba06b496ec80def32941b5b2889918720e3e7aa6ffb811fbe7c6 |
| Human bone marrow CD34+ haematopoiesis, replicate 1; 5,780 cells | Setty et al., 2019 | Human Cell Atlas project 091cf39b-01bc-42e5-9437-f419a66c8a45. Retrieved with scvelo.datasets.bonemarrow(). File bonemarrow_human_raw.h5ad, 169,575,532 bytes, sha256 12222efe4a9dd5916fa279860a2a4fdec383bd2e0db0249a1cd18c549c4a4c2c |
| Mouse gastrulation, erythroid lineage; 9,815 cells | Pijuan-Sala et al., 2019 | ArrayExpress: E-MTAB-6967. Retrieved with scvelo.datasets.gastrulation_erythroid(). File erythroid_raw.h5ad, 485,759,710 bytes, sha256 0af49504137dc8dc930a19e3534243a121da1ddddbe28ebc5fab0470294d60d4 |
| Mouse dentate gyrus; 2,930 cells, 13,913 genes | Hochgerner et al., 2018 | GEO: GSE95753; 10x sub-series GSE95315, sample prefix 10X43_1 (BioProject PRJNA378266). Retrieved with scvelo.datasets.dentategyrus(). File dentategyrus_raw.h5ad, 24,878,752 bytes, sha256 6fbf1ec64e0fba6d18d14bc342b3ba2aab8133972c1e50cb2cb717d4cc336871 |
| Human peripheral blood mononuclear cells; 65,877 cells | Zheng et al., 2017 | SRA: SRP073767 (BioProject PRJNA318252). Retrieved with scvelo.datasets.pbmc68k(). File pbmc68k_raw.h5ad, 123,707,283 bytes, sha256 c93b1ccad909b6a41539a57975737bd946ea1becce066c250aca129d8dfa26fb |
| **Software and algorithms** | | |
| velocyto, run as scVelo 0.3.4 deterministic mode | La Manno et al., 2018 | doi:10.1038/s41586-018-0414-6 |
| scVelo 0.3.4, stochastic and dynamical modes | Bergen et al., 2020 | doi:10.1038/s41587-020-0591-3 |
| CellRank 2.0.7, over scVelo dynamical | Weiler et al., 2024; Lange et al., 2022 | doi:10.1038/s41592-024-02303-9; doi:10.1038/s41592-021-01346-6 |
| dynamo-release 1.5.3 | Qiu et al., 2022 | doi:10.1016/j.cell.2021.12.045 |
| UniTVelo 0.2.5.2 | Gao et al., 2022 | doi:10.1038/s41467-022-34188-7 |
| veloVI 0.3.1 | Gayoso et al., 2024 | doi:10.1038/s41592-023-01994-w |
| scvi-tools 1.4.2, inference backend of veloVI | Gayoso et al., 2022 | doi:10.1038/s41587-021-01206-w |
| VeloVAE 0.1.2 | Gu et al., 2022 | PMLR 162, 7887-7901; arXiv:2207.04166 |
| MultiVelo 0.1.5 | Li et al., 2023 | doi:10.1038/s41587-022-01476-y |
| scanpy 1.11.5 | Wolf et al., 2018 | doi:10.1186/s13059-017-1382-0 |
| anndata 0.11.4 | Virshup et al., 2024 | doi:10.21105/joss.04371 |
| NumPy 2.2.6 | Harris et al., 2020 | doi:10.1038/s41586-020-2649-2 |
| SciPy 1.15.2 | Virtanen et al., 2020 | doi:10.1038/s41592-019-0686-2 |
| scikit-learn 1.7.2 | Pedregosa et al., 2011 | Journal of Machine Learning Research 12, 2825-2830 |
| pandas 2.3.3 | McKinney, 2010 | doi:10.25080/Majora-92bf1922-00a |
| Matplotlib 3.10.9 | Hunter, 2007 | doi:10.1109/MCSE.2007.55 |
| PyTorch 2.14.0+cpu | Ansel et al., 2024 | doi:10.1145/3620665.3640366 |
| Python 3.10.21 | Python Software Foundation | https://www.python.org |
| PyYAML | Not applicable | No associated publication |
| Code and configuration for this study | This paper | [GitHub URL; Zenodo DOI] |

### **Notes**

Versions in the Software and algorithms section are those of the evaluation environment, in which every measure reported in the paper was computed. The method implementations run in separate environments of their own, and Table 1 of the manuscript gives the scanpy, anndata, NumPy and SciPy version of each panel entry; those versions differ between entries and the two tables are therefore not expected to agree.

The loader addresses are not pinned to a release, so the digest rather than the address identifies the file that was processed. On 4 December 2026 the dentate gyrus loader was re-run and returned a file identical to the archived one byte for byte, digest included. The other four datasets were not re-tested.

Cell counts are those of the scVelo distributions. Of the five, only the bone marrow count of 5,780 is also a number reported in the source publication, where it is replicate 1; the remaining four are subsets assembled by scVelo and do not appear in the papers cited.

veloAE is implemented in the repository but produced no completed runs and is not a panel entry, so no version is listed for it. Qiao and Huang (2021) is cited in the manuscript as related work rather than as a method under test.

Full citations for every entry in the SOURCE column are given in the reference list of the manuscript.
